# What Does a Spaceflight-Derived Machine Learning Model Detect in Human Muscle?

**DOI:** 10.64898/2026.12.29.777373

**Authors:** Ana Alícia Medina, Massimiliano Patacchiola

## Abstract

Muscle loss due to aging is a major issue in humans, causing a substantial deterioration in health and wellness, a condition known as sarcopenia. A similar loss affects astronauts, a pattern observed across many missions in the last decades. Mice flown on the International Space Station are a useful proxy to study both conditions, and a recent study by Ball *et al.* reported that gene patterns from these mice separated older men with sarcopenia from controls. If this holds, spaceflight mice could speed up research on muscle loss in humans. However, models carried from mice to humans often fail on unseen test subjects, or follow signals broader than the condition they were built for. This paper reproduces the published regression exactly and tests the model of Ball *et al.* on four sarcopenia cohorts, including two not used in the original work. A three-component classifier derived from the published components was frozen, with its coefficients fixed and genes standardized within each cohort. The area under the receiver operating characteristic curve (AUC), where 0.5 means chance, was 0.55 (95% confidence interval, 0.45 to 0.64) in the four cohorts and 0.54 in the two new ones. The test had 80% power to detect an AUC of 0.64, and the AUC of 0.72 obtained when the same people chose and tested the components lay outside the interval. In exploratory analyses of 31 cohorts and 1,282 muscle samples from about 1,130 people, the model ranked people better in disease-related weakness (median AUC 0.80) and aging (0.79) than in sarcopenia (0.56), but 40 of 47 references, including a model without mouse data, showed the same ordering, and the difference was not significant within RNA sequencing cohorts or with each laboratory counted once. The model scored 0.653 overall, similar to a model built from human data alone (0.655) and below three mouse muscle references from Earth. Specificity for sarcopenia was therefore not demonstrated, and no advantage of spaceflight data was detected. The code to reproduce the experiments is released under an open source license.

## INTRODUCTION

Skeletal muscle needs mechanical load. In space, the habitual load of gravity on the muscles is much lower, and the muscles of astronauts become smaller and weaker. ^1^ On Earth, many older adults develop sarcopenia, a loss of muscle strength and mass that takes away mobility and independence. ^2^ Both conditions involve loss of muscle and lower mitochondrial function. ^3, 4^ Spaceflight could work as an accelerated model of muscle aging, since a mouse mission lasts weeks, while human aging takes decades. The National Aeronautics and Space Administration (NASA) shares the gene expression data of many mouse missions, ^5^ so this idea can be tested with public data. However, results from mice do not always hold in humans, ^6, 7^ and two conditions that look alike may have different causes.

TransComp-R is one of the most recent and successful machine learning methods made to carry information from animals to humans. ^8, 9^ It works in three steps: it finds the main patterns of gene activity in the animal, it measures how strongly each person shows each pattern, and it tests whether those measures differ between patients and controls. Ball *et al.* ^10^ applied it to mice flown on the International Space Station. Three patterns, the Principal Components (PCs) PC3, PC4, and PC6, were associated with sarcopenia in a cohort of 40 older men from Singapore.

That result leaves two issues that are critical for its usage. The first issue is generalization. A model is useful only if it works in people it has never seen. A model built with 40 people can perform well by chance and fail in new people, a known problem of machine learning with small samples. ^11^ The second issue is related to specificity. Many conditions change muscle, so a pattern found in spaceflight may not be about spaceflight, or about sarcopenia. A pattern that only follows age cannot tell an older person with sarcopenia from an older person without it, and that is exactly the decision a marker of sarcopenia must make.

Following the issues described above, the research question was: **what does a machine learning model derived from spaceflight mice detect in human muscle?**

The main research question was divided into four questions, one for each part of the study (**Figure A1** in the *Appendix*). Each part depends on the one before it. Part 1 checks the starting point, Part 2 addresses the first doubt, and Parts 3 and 4 address the second.

1. **Replication: can the published result be repeated?** If the published regression cannot be reproduced, a failure in new people could come from a wrong implementation. The original code is in R; the analysis was written again in open Python code with automatic tests, ^12^ and the authors’ R code was also run.
2. **Generalization: does the model find sarcopenia in other people?** The model was trained in Singapore, frozen, and applied to four other sarcopenia cohorts: Hertfordshire and Jamaica, which were used by Ball *et al.* ^10^, and Zuo and Perez, which were not. Performance was measured with the area under the receiver operating characteristic (ROC) curve (AUC), the probability that the model gives a higher value to a random person with sarcopenia than to a random control; 1 is a perfect ranking and 0.5 is chance.
3. **Discovery: what does the model detect?** Ball *et al.* ^10^ tested the model only in sarcopenia and immobilization. Here the frozen model was applied to a panel of 31 cohorts in eight categories, such as aging, disease-related weakness, and bed rest, which is used on Earth to imitate weightlessness, ^13^ and the genes behind it were examined.
4. **Spaceflight: does the signal come from spaceflight?** A good result with a spaceflight reference does not show that spaceflight is needed: mice that never left Earth, or human data alone, could give the same result. Ball *et al.* ^10^ changed the human data and kept the mouse reference: after immobilization, only PC4 separated the groups. The present study did the opposite: it kept the human data and changed the reference, comparing the original model with 46 other references and 500 random models built from the same mice.

### Machine learning models for sarcopenia

Machine learning is used for sarcopenia in three main ways. The first uses clinical data. A recent meta-analysis of 20 studies found a pooled AUC of 0.89 for models that predict sarcopenia, but of 0.85 for models tested in external data, and half of the studies were at high risk of bias. ^14^ The second uses images: deep learning outlines skeletal muscle on computed tomography with close agreement with manual tracing (pooled Dice coefficient of 0.94), which makes muscle mass faster to measure. ^15^ The third uses molecular data from muscle. A clock trained on the DNA methylation of 682 muscle samples estimates age with a median error of 4.6 years, ^16^ which shows how strongly age is written in muscle molecules. Several gene expression studies have selected biomarkers of sarcopenia with LASSO, random forests, or gradient boosting in the same public cohorts used here. One trained a model in Zuo and tested it in Singapore, with an AUC of 0.74 (95% CI: 0.56–0.88); ^17^ another chose its genes by comparing older with younger muscle and reported them as a screening model for sarcopenia. ^18^ Methods that carry information across species form a separate group. found In Translation learns how mouse gene expression maps to human gene expression, ^19^ and TransComp-R, the method of Ball *et al.* ^10^, projects human data onto the main patterns of an animal model. ^8, 9^ Across these groups, two gaps recur: models are rarely tested frozen in independent people, and they are rarely asked whether they detect the condition itself or broader changes, such as age, that come with it. This study addresses both gaps for the spaceflight model.

#### Contributions and originality

This study goes beyond replication. Ball *et al.* ^10^ asked whether patterns from spaceflight mice were associated with sarcopenia in the cohort where the model was built. The model was tested here in three ways that the original study did not use: 1) frozen in new people, including two cohorts never used with it, with nothing refitted on the test data; 2) across 31 cohorts of eight conditions, to show what it detects and not only whether it detects sarcopenia; and 3) against 46 other references (other spaceflight tissues, mouse muscle from Earth, and human data alone) and 500 random models from the same mice, keeping the human data and changing the reference, to test whether spaceflight itself carries the signal. Open-source, tested Python code that repeats the published analysis exactly is also released. These experiments led to a new conclusion about the TransComp-R model. The model separated aging and disease groups better than sarcopenia groups, with no detected advantage of spaceflight data.

## METHODS AND PROCEDURES

### Datasets

Only public data were used, and no new samples were collected from people or animals. The human data are de-identified gene expression data that the original studies deposited in public repositories; those studies collected the samples under their own ethical approval and consent, as described in their publications. This secondary analysis had no contact with participants and no access to identifying information, and it was not submitted to an ethics committee. The mouse spaceflight data come from the NASA Open Science Data Repository ^5^ and the human data from the Gene Expression Omnibus (GEO). ^20^ for readability, each dataset has a short name, given in **Table 1** and in **Table A2** of the *Appendix*. Only these names are used in the text.

**Table 1.** Short names and origin of the datasets discussed in the text. Genes is the number of genes that are also in the published mouse loadings (12,484 at most). In Cast-14d the same 24 people gave both samples. The other mouse datasets named in the text are flight-EDL (OSD-665), Earth-Unloading (GSE237099), Earth-Denervation (GSE312514), and Earth-Aged (GSE305875).

| **Short name** | **Accession** | **Where the data come from** | **Case compared with control** | **Sex** | **Muscle** | **Cases** | **Controls** | **Genes** |
|---|---|---|---|---|---|---|---|---|
| **Flight-Quad** | OSD-103 | Space station, NASA | Flight *vs.* ground mice | Female | Quadriceps | 6 | 6 | 12,484 |
| **Singapore** | GSE111016 | Singapore | Sarcopenia *vs.* control | Male | Vastus lateralis | 20 | 20 | 12,484 |
| **Hertfordshire** | GSE111006 | Hertfordshire, UK | Sarcopenia *vs.* control | Male | Vastus lateralis | 4 | 28 | 12,484 |
| **Jamaica** | GSE111010 | Jamaica | Sarcopenia *vs.* control | Male | Vastus lateralis | 9 | 14 | 12,484 |
| **Zuo** | GSE226151 | West China Hospital, Chengdu, China | Sarcopenia *vs.* healthy older adults | 10 men and 10 women per group | Skeletal muscle, not named | 20 | 20 | 11,913 |
| **Perez** | GSE167186 | McMaster University, Canada | Sarcopenia *vs.* healthy older men | Male | Vastus lateralis | 24 | 29 | 8,458 |
| **LeanMass** | GSE174106 | PROOF cohort, France | Lost *vs.* gained or kept high lean mass, age about 80 | 33 men and 29 women | Vastus lateralis | 22 | 40 | 12,007 |
| **Cast-14d** | GSE14901 | Young adults, data from the Buck Institute, USA | After *vs.* before 14 days with one leg immobilized | 12 men and 12 women | Vastus lateralis | 24 | 24 | 11,623 |

#### Mouse reference

Flight-Quad has ribonucleic acid (RNA) sequencing of the quadriceps of 12 female mice. ^21, 22^ Six mice spent about 37 days on the International Space Station and six stayed on the ground. The patterns of the original model come from these mice, so they are called the reference. The NASA experiment used only females.

#### Original human cohorts

Ball *et al.* ^10^ used three cohorts of older men: Singapore, Hertfordshire, and Jamaica. ^4^ The components were chosen in Singapore, so here it is used only for training. A test with the same people would look better than it should. In Hertfordshire and Jamaica, some people had only one sign of sarcopenia, either low muscle mass or low strength and function. They are neither clear cases nor clear controls. The code of Ball *et al.* ^10^ removes them, and the same was done here: eight people in Hertfordshire and 16 in Jamaica.

#### New sarcopenia cohorts

Two cohorts that Ball *et al.* ^10^ did not use were found in GEO with a directed search, not a systematic review, and added: Zuo, deposited by West China Hospital, in Chengdu, China, ^23^ and Perez, recruited around McMaster University, in Canada. ^24^ They were chosen for three reasons. They compare people with sarcopenia with older people without it, which is the comparison of the original model. They measure human muscle with RNA sequencing. Their gene counts are public, so the same processing can be applied.

Each study also had people who do not fit this comparison. In Zuo, 20 people with pre-sarcopenia were removed, because they are between the two groups. In Perez, 19 young men were removed, because a comparison with young people would measure aging and not sarcopenia, and four samples were removed because they had no group label. No other person was removed or resampled, and the labels of the original authors were kept, without a new definition of sarcopenia.

#### Men and women

The model of Ball *et al.* ^10^ was trained and validated only in men, and Perez also has only men, according to the source articles. Zuo has 10 men and 10 women in each group. Because both groups have the same number of each sex, sex cannot by itself create a difference between cases and controls. A model trained in men could still work worse in women, so men and women of Zuo were also analyzed separately (**Table 2**). Nobody was removed because of sex, because keeping only men would leave 10 cases and 10 controls.

**Table 2.** Main results repeated after each change. The comparison between categories is explained in Part 3. Values in parentheses are 95% confidence intervals. The p-values come from the exact Mann-Whitney test, which compares the AUCs of each category with those of sarcopenia by their ranks; they are before correction unless stated. Rows 6 to 12 are the additional analyses described in the *Methods*; their plan was saved before they were run. The last row was added after a later review, without a saved plan.

| **Question** | **Change** | **All data** | **After the change** | **Effect on the conclusion** |
|---|---|---|---|---|
| **Do the women of Zuo explain its low AUC?** | Men and women of Zuo separately | AUC 0.46 (0.28–0.64) | Men 0.36 (0.14–0.62); women 0.55 (0.28–0.81) | None: the lowest AUC is in men, the sex used for training |
| **Does the unknown muscle of Zuo change the generalization test?** | Sarcopenia cohorts together, without Zuo (three cohorts) | AUC 0.55 (0.45–0.64) | AUC 0.59 (0.48–0.70) | None: the interval still includes 0.5 |
| **Does leaving PC2 out change the generalization test?** | Model with the four components of the published regression (PC2, PC3, PC4, PC6) | AUC 0.55 (0.45–0.64) | 0.59 (0.49–0.68); without Zuo, 0.60 (0.49–0.70) | None: the intervals still include 0.5 |
| **Does Zuo change the comparison between categories?** | Panel without Zuo | Difference of 0.23 for aging (*p* = 0.012) and for disease (*p* = 0.016) | 0.22 for both (*p* = 0.034 and *p* = 0.032) | Same difference; *p* = 0.06 after Holm correction |
| **Does the definition of LeanMass change the comparison between categories?** | Panel without LeanMass | Same as above | 0.22 for both (*p* = 0.034 and *p* = 0.032) | Same difference; *p* = 0.06 after Holm correction |
| **Does joining cohorts hide or create a signal?** | Only case–control pairs of the same cohort; random-effects meta-analysis | AUC 0.55 (0.45–0.64) | 0.56 (0.45–0.66); meta-analysis 0.55 (0.41–0.69), *I*<sup>2</sup> = 0% | None |
| **Do cohorts of the same laboratory inflate the category test?** | Each laboratory counted once | 0.23 for both; *p* = 0.024 after Holm correction | 0.30 and 0.27; *p* = 0.063 after Holm correction | Larger difference, weaker evidence |
| **Does ignoring the pairs hide a bed rest signal?** | Change within the same person, five bed rest cohorts | Median AUC 0.56 | Score moved toward the case state in a median of 40% of people | None: bed rest is still not followed |
| **Do missing genes explain the result in Perez?** | Model trained again with only the genes of Perez | AUC 0.59 (0.43–0.74) | 0.57 (0.41–0.73) | None |
| **Does age explain the AUCs?** | Age-adjusted AUC in the nine cohorts where possible | — | Mean change −0.03 in sarcopenia, −0.05 in frailty, +0.03 in disease | Small; aging cohorts cannot be adjusted |
| **Do references with more components have an advantage?** | Three components for every reference | 11th of 47; human-only −0.003 | 9th of 45 trained references; human-only 0.004 (−0.075 to 0.058) | None |
| **Does resampling people change the comparison of references?** | People resampled in the paired cohorts | 76th percentile of random models (42–96) | 76th (41–93) | None |
| **Does the way genes are standardized change the results?** | Each gene standardized with the mean and standard deviation of the controls of its cohort, in every cohort | AUC 0.55 (0.45–0.64); category differences 0.23 and 0.23 | AUC 0.56 (0.46–0.65); differences 0.25 and 0.32 (*p* = 0.008 and 0.016 after Holm correction) | None; retrospective, because it uses the labels of the test cohorts |

#### Muscle

All cohorts use the vastus lateralis, a muscle of the thigh, except possibly Zuo. The GEO and Sequence Read Archive (SRA) records of Zuo say only “skeletal muscle”, so its muscle is treated as unknown. The cohort was kept because it meets the three criteria above, and the main results were repeated without it (**Table 2**).

#### Panel of 31 cohorts

To learn what the model detects, 27 more cohorts of the vastus lateralis were added to the four sarcopenia cohorts, each from a published study (**Table A2** in the *Appendix*). ^25–50^ Together, the 31 cohorts have 1,282 muscle samples from about 1,130 people. Only this muscle was accepted, because it is the muscle of the original human cohorts, and different muscles have different gene expression. One of the 27, Cast-14d, is the immobilization dataset of Ball *et al.* ^10^; the other 26 were not used by them.

LeanMass is counted as sarcopenia because its authors use this word, but they define it by the loss of lean mass over the years, according to the description of the GEO series; ^51^ no publication linked to this series was found. Nine people with stable low lean mass and one with another label were left out, because they neither lost lean mass nor kept it high. Because the definition is different, the main test was repeated without this cohort. In all cohorts, the case is the more affected state, for example older, ill, after bed rest, or before training. This direction was set from the descriptions of the samples, before the expression data were examined, so the results could not influence it.

#### Repeated samples and related cohorts

No GEO sample identifier appeared in more than one cohort. Within each platform used by at least two panel cohorts (RNA sequencing, 15 cohorts; one microarray platform, five cohorts), the expression profiles of samples from different cohorts were also compared, and none was correlated above 0.90 (maximum 0.75), so no sample was found twice. This check cannot prove that all participants are different, because some cohorts were deposited by the same laboratory. Cohorts with the same GEO contact person or institute were therefore grouped, and the comparison between categories was repeated with each group counted once (**Table 2**).

### Part 1: Replication

The first part repeats the analysis of Ball *et al.* ^10^, so every processing step follows their code. Each step has a reason. In RNA sequencing data, a gene was kept only if it had at least 10 reads in at least two samples, because genes with almost no reads are mostly noise. The counts were then transformed with log_2_(*x* + 1), because read counts are very skewed and the logarithm puts high and low counts on a comparable scale; the 1 avoids the logarithm of zero. finally, each gene was standardized within its cohort to a mean of 0 and a standard deviation of 1. The cohorts come from different laboratories and techniques, so their raw values cannot be compared; after this step, a value says how far a gene is above or below the average of its own cohort. The original study used only RNA sequencing. The panel of Part 3 also has microarrays, which have no reads, so they received only the standardization: values were used as deposited (already on a logarithmic scale), probes of the same gene were averaged, and the genes were standardized within each cohort.

Principal component analysis (PCA) summarizes thousands of genes in a few patterns called principal components (PCs). ^52^ A *loading* tells how much a gene counts in a component, and a *score* tells how strongly a person shows that component. Ball *et al.* ^10^ calculated the components from the 12 mice of flight-Quad and published the loadings of seven of them for the 12,484 genes that have a match in humans. If *X* is the human expression matrix and *Q* is the mouse loading matrix, the scores are

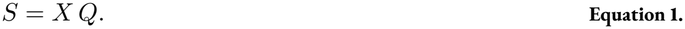

In Singapore, *X* has 40 rows (people) and 12,484 columns (genes), *Q* has 12,484 rows (genes) and 7 columns (components), and *S* has 40 rows and 7 columns: one score for each person and component. In other cohorts only the genes shared with *Q* are used, so *X* has fewer columns and *Q* fewer rows (**Table 1**).

No component was calculated from human data in this part. As in the original study, least absolute shrinkage and selection operator (LASSO) regression ^53^ selected the components. LASSO sets the coefficients of weak inputs to zero, so it keeps only the components that help. five-fold cross-validation was repeated 20 times; in each repeat, the strength of the penalty was chosen among 30 values (from 10*^−^*^3^ to 10^2^) by cross-validated accuracy, and a component was kept when its coefficient was not zero in at least 10 repeats. A logistic regression then tested the selected components together, with sarcopenia as the outcome. The p-values were compared with the published ones and with the authors’ R code, run in a Docker container, a fixed software environment that gives the same result on any computer.

### Part 2: Generalization

A logistic regression with PC3, PC4, and PC6, called here the three-component classifier, was trained in Singapore. It is derived from the published regression but is not the same model: PC2 was left out because it was not significant in the original regression, and the published claim is about the other three. A model with all four components was tested as a sensitivity analysis (**Table 2**). The trained model is

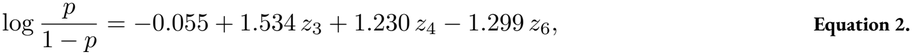

where *p* is the predicted probability of sarcopenia and *z*_3_, *z*_4_, and *z*_6_ are the scores divided by their standard deviations in Singapore (1245.7, 484.1, and 651.8). These numbers were then frozen. for each new cohort, the scores were calculated with the genes shared with the mouse loadings, and **Equation 2** was applied without refitting, so no new cohort changed the coefficients. The genes of each cohort, however, were standardized within that cohort (Part 1), as in the original code. A person’s score therefore depends on the other people of the same cohort, and the test measures how well the model ranks people within a cohort, not how it would score a single new patient.

Performance was measured with the AUC, defined in the *Introduction*. ^54^ A value below 0.5 means that the order is reversed. The AUC was chosen because it needs no cut-off and does not change with the proportion of cases and controls, although its precision depends on the size of the groups. Confidence intervals come from 2,000 bootstrap resamples of cases and controls; the resamples reuse each person’s score, so the standardization was not repeated. for the four cohorts together, the AUC joins cases and controls from different cohorts, so it was also calculated with only pairs from the same cohort, and the four cohort AUCs were combined in a meta-analysis (*Additional analyses*, below). No AUC was fixed in advance as the threshold of a successful transfer, and none is introduced here; the precision of the test is described instead (*Additional analyses*).

### Part 3: Discovery

The frozen model was applied to the 31 cohorts. Some categories have many cohorts and others have one, so the median AUC of each category was calculated first. The overall score is the mean of the eight medians:

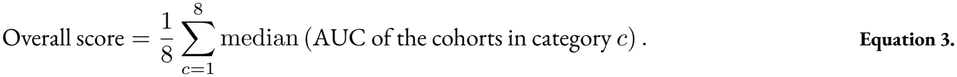

Two tests were made. In the first, the medians for aging and for disease-related weakness were compared with the median for sarcopenia. The confidence interval of each difference comes from 2,000 bootstrap resamples. Because the cohort is the real unit of the comparison, an exact Mann-Whitney test, which compares two groups of values by their ranks, was also made between cohorts, with Holm correction for the two comparisons. In the second, the sarcopenia labels of Singapore were shuffled 1,000 times and the logistic model was trained again each time with PC3, PC4, and PC6 held fixed, so the test is conditional on these components and does not repeat their selection. If the labels carry no information, the true model should look like the shuffled ones. The plan also included a split of the variation of the AUCs between cohorts and references, which is reported in the *Appendix*.

To see what the three components contain, their loadings were analyzed with pre-ranked gene set enrichment analysis (GSEA), ^55^ which tests whether the genes of a pathway gather at the top or at the bottom of a ranked list. The Hallmark ^56^ and Kyoto Encyclopedia of Genes and Genomes (KEGG) ^57^ collections were used (MSigDB Hallmark 2020 and KEGG 2021 Human, as distributed by Enrichr), with gseapy 1.3.1, 1,000 permutations, gene sets of 5 to 500 genes, and all genes of the published loadings as the ranked list; the false discovery rate was computed within each component and collection. In Singapore, an oxidative phosphorylation (OXPHOS) score, the mean standardized expression of the leading OXPHOS genes of PC3, was compared with the three scores and with the frozen model. finally, the components were applied to 791 muscle samples of the Genotype-Tissue Expression project (GTEx), ^58^ and the effect of age on each score was estimated with a linear model adjusted for sex, circumstances of death, time until the sample was preserved, and RNA quality. As a reference, 200 random gene weightings went through the same model.

These tests are exploratory. The plan of the first two was written before they were run, but the category medians were already known.

### Part 4: Spaceflight

Part 4 repeats the training and the evaluation with other references. The training cohort, the 31 evaluation cohorts, and the metric stay the same, so the references can be compared directly. There are 47, all listed in **Table A3** of the *Appendix*:

- the original model (PC3, PC4, and PC6 of flight-Quad), and all seven components of flight-Quad;
- 39 other spaceflight datasets from NASA, 10 from muscle and 29 from other tissues, each with its own components;
- three mouse muscle datasets from Earth: Earth-Unloading (hind legs kept off the ground), Earth-Denervation (muscle without its nerve), and Earth-Aged (old mice in a diet study);
- a human-only model with seven components calculated from Singapore, without any mouse data;
- two fixed human scores that need no training: an axis of muscle aging from GTEx and a score of all Hallmark OXPHOS genes.

In total, 40 spaceflight datasets were used. In addition, 500 random models were built from random directions in the flight-Quad data: each direction is a combination of the 12 mice with random Gaussian weights, applied to the centred mouse data, so it lies in the same space as the real components. Each random model was trained in Singapore exactly like the original model. Each has three directions, so it has the same number of inputs as the original model. Unlike the real components, random directions are not ordered by how much of the mouse variation they explain, but they lie in the same space of 12 mice and are trained and evaluated in the same way, so they show how well an arbitrary pattern of these mice does. They come from the same 12 mice, so they test whether PC3, PC4, and PC6 are special among the patterns of these mice. The Earth and human references test whether spaceflight itself matters.

The plan and the script of this part were written, and their Secure Hash Algorithm 256 (SHA-256) hashes, digital fingerprints that change if a file changes, were saved before any alternative reference was evaluated. The plan required the original model to exceed the 95th percentile of the random models. The results of the original model in the panel were already known. The confidence intervals, from 1,000 bootstrap resamples, were added later.

### Additional analyses

Five analyses were added later, to test the robustness of the main results (**Table A1** in the *Appendix* gives the status of every analysis). Their plan, with the metrics and the rule for interpreting each result, was written and its SHA-256 hash saved before they were run. All five are exploratory checks of robustness, not new confirmatory tests.

### Paired samples and related cohorts

In the 10 cohorts where the same people gave a sample before and after an intervention, confidence intervals were calculated again by resampling people instead of samples. A measure of change within each person was also calculated: the share of people whose score moved toward the case state, with an exact sign test. The comparison between categories was repeated with cohorts of the same laboratory counted once.

### Comparisons within each cohort

The AUC of the four sarcopenia cohorts was calculated again with only case–control pairs from the same cohort. The four AUCs were also combined in a random-effects meta-analysis on the logit scale, ^59^ with standard errors from the method of Hanley and McNeil, ^60^ and with the Hartung-Knapp-Sidik-Jonkman confidence interval, which is suited to few studies. ^61^ Heterogeneity was summarized with *I*^2^, the share of the variation between cohorts that chance does not explain. With four cohorts, heterogeneity is poorly estimated, and two of them come from the same study as the training cohort.

### Missing genes

The share of each component that remains in a cohort was measured as the retained loading energy,

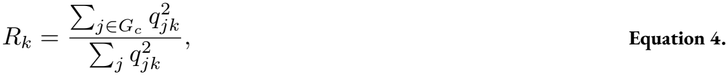

where *q_jk_* is the loading of gene *j* on component *k* and *G_c_* is the set of genes of cohort *c*. In Singapore, scores calculated with all genes were also correlated with scores calculated with only the genes of each cohort. for cohorts with less than 90% of the genes, the model was trained again in Singapore with only those genes.

### Equal number of components

Part 4 was repeated with exactly three components for every trained reference, the number of the original model. The three were chosen in Singapore only, with the LASSO procedure of Part 1: the three components kept most often. Applied to the seven components of flight-Quad, this rule chose PC3, PC4, and PC6, the components of the original model. As a second rule, the first three components were used. The fixed GTEx and OXPHOS scores were not changed.

### Analyses added after a later review

Four further checks were added after all main results were known, without a saved plan; they are exploratory. first, standardization: in the main analysis each gene is standardized with all the people of its cohort, so its mean and standard deviation depend on the proportion of cases. A shift of a gene moves every person of a cohort by the same amount and cannot change an AUC within one cohort, but the standard deviation can, and both can change the AUC of cohorts joined together. Each gene was therefore standardized again with the mean and standard deviation of the controls of its cohort, in every cohort including Singapore, and all results of Parts 2 and 3 were recalculated. This check uses the labels of the test cohorts, so it is a retrospective sensitivity analysis, not a new validation. Second, net gene weights: the frozen model is linear in the standardized genes, so it gives each gene *j* one weight,

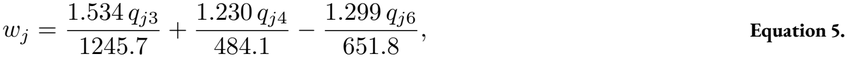

with the coefficients and standard deviations of **Equation 2**. It was checked that *Xw* reproduces the output of the model in every cohort up to a constant, and the weights were analyzed with the same pre-ranked GSEA as the components. They were also correlated, across genes, with the mean case-minus-control difference of each category (Spearman). Third, precision: the smallest AUC that each generalization test could detect with 80% power (two-sided *α* = 0.05) was computed with the variance of Hanley and McNeil ^60^ and checked by simulation. fourth, the records of Zuo in GEO and SRA and its count file were examined for the genome that was used.

### Age

Age is the outcome of the aging cohorts and does not change within a person in the paired cohorts, so it was adjusted only in unpaired cohorts of the other categories, and only where it was recorded for at least 90% of the people. The score of the model was corrected for age with a linear model fitted in the controls, and the AUC was calculated again. ^62^ No missing age was imputed.

### Code and data availability

The code, the plans of parts 3 and 4, and the result tables are available in the public repository of this study. ^12^

The plan and the results of the additional analyses are in the folders docs/revision_2026-11 and results/revision; the four checks added after the later review are the scripts exp6 to exp9 of scripts/revision. The repository also has 30 automatic tests of the code, a script that draws every figure from the saved results, and a script that checks every number of this text against them. The analyses used Python 3.12 with NumPy 2.5, pandas 3.0, SciPy 1.18, scikit-learn 1.9, and statsmodels 0.14; all random seeds are fixed in the configuration files. for the references other than the published loadings, mouse genes were matched to human genes with the one-to-one orthologs of the Mouse Genome Informatics homology table.

### Summary of the choices

The reason for each choice that could change the results is reported in **Table 3**.

**Table 3.** Choices made in this study and the reason for each one.

| **Subject** | **Choice** | **Reason** |
|---|---|---|
| **Training data** | Only Singapore | It is the cohort where Ball *et al.*<sup>**10**</sup> chose the components |
| **Partial sarcopenia** | Removed (8 in Hertfordshire, 16 in Jamaica) | Same rule as the original code; neither clear cases nor clear controls |
| **Pre-sarcopenia** | Removed (20 in Zuo) | They are between the two groups that the model compares |
| **Young men** | Removed (19 in Perez) | The comparison would measure aging and not sarcopenia |
| **No group label** | Removed (4 samples in Perez) | They cannot be placed in a group |
| **Sex** | Men and women kept | Equal numbers in both groups of Zuo; also analyzed separately |
| **Muscle** | Vastus lateralis in the panel | Same muscle as the original human cohorts |
| **Scale** | Genes standardized within each cohort | Same as the original code; cohorts were measured with different techniques |
| **Components** | PC3, PC4, and PC6 | They are the components of the published claim |
| **Frozen model** | Coefficients fixed; genes standardized within each new cohort | A model refitted on the test data is not being tested; the test is at the level of the cohort |
| **Metric** | AUC | No cut-off is needed, and group sizes do not matter |
| **Overall score** | Mean of the category medians | Categories with many cohorts do not dominate |
| **Different definition** | Main test repeated without LeanMass | It defines sarcopenia by the loss of lean mass over time |
| **Unknown muscle** | Zuo kept; main results repeated without it | It meets the three criteria; the effect is shown in **Table 2** |
| **Paired samples** | AUC without the pairs; resampling of people and change within each person as checks | The same measure is used in all 31 cohorts; the checks respect the pairs |

## RESULTS

Parts 1 and 2 test the published claim with a model fixed by the original study, so nothing was chosen with the new cohorts. Part 3 is exploratory, and Part 4 follows a plan saved before it was run. The additional analyses of the *Methods* are checks of robustness; they are summarized in **Table 2**, and their details are in the *Appendix*.

### The published result can be repeated

LASSO selected the same four components as the original study: PC2, PC3, PC4, and PC6. The Python code and the authors’ R code, both with the published loadings, gave the published p-values to four decimal places (**Table 4**). When the R code was run from the start, the values changed slightly because the database that matches mouse and human genes had changed (12,503 genes instead of 12,484). The conclusion did not change.

**Table 4.** P-values of the regression in Singapore. The regression also includes PC2 (*p* = 0.154 in this study).

| **Component** | **Published** | **Python, this study** | **R code, published loadings** | **R code, current gene database** |
|---|---|---|---|---|
| **PC3** | 0.0286 | 0.0286 | 0.0286 | 0.0273 |
| **PC4** | 0.0371 | 0.0371 | 0.0371 | 0.0367 |
| **PC6** | 0.0253 | 0.0253 | 0.0253 | 0.0218 |

A small p-value does not mean a good prediction: the scores of people with and without sarcopenia overlap on every component (**Figure A2** in the *Appendix*). When the components were chosen and tested in the same 40 people, the AUC was 0.72. When they were chosen without the people used for testing, which is called nested cross-validation, ^63^ the AUC fell to 0.61 (five outer folds repeated four times; the LASSO selection and the scaling of the scores were repeated inside each training fold, the standardization of genes, which uses no labels, was done once in all 40 people, and the AUC is the mean of the 20 test folds). Because the genes were standardized before the folds were made, this estimate describes discrimination within a cohort, not a fully inductive pipeline in which every step is learned without the test people. Part of the performance came from using the same people twice, an early sign that the model would struggle in new people.

### The model did not show reliable discrimination of sarcopenia in other people

The frozen model was then applied to the four sarcopenia cohorts that were not used for training (**Figure 1**). Every confidence interval includes 0.5. With the four cohorts together, the AUC was 0.55 (95% CI: 0.45–0.64). There was no evidence that the model separates people with and without sarcopenia; the upper limit of the interval was 0.64. With 57 cases and 91 controls, the test had 80% power to detect an AUC of 0.64 and more than 99% power to detect 0.72, the AUC in Singapore when the same people chose and tested the components, which lies outside the interval. A weak effect cannot be excluded: the nested estimate in Singapore (0.61) lies inside the interval. In the two new cohorts together (44 cases and 49 controls), the detectable AUC was 0.67, and in a single cohort it ranged from 0.72 in Perez to 0.90 in Hertfordshire, so no single cohort could show a moderate effect on its own. The highest value, 0.72, comes from Hertfordshire, a cohort with only four cases, and its interval goes from 0.46 to 0.93.

**Figure 1.**
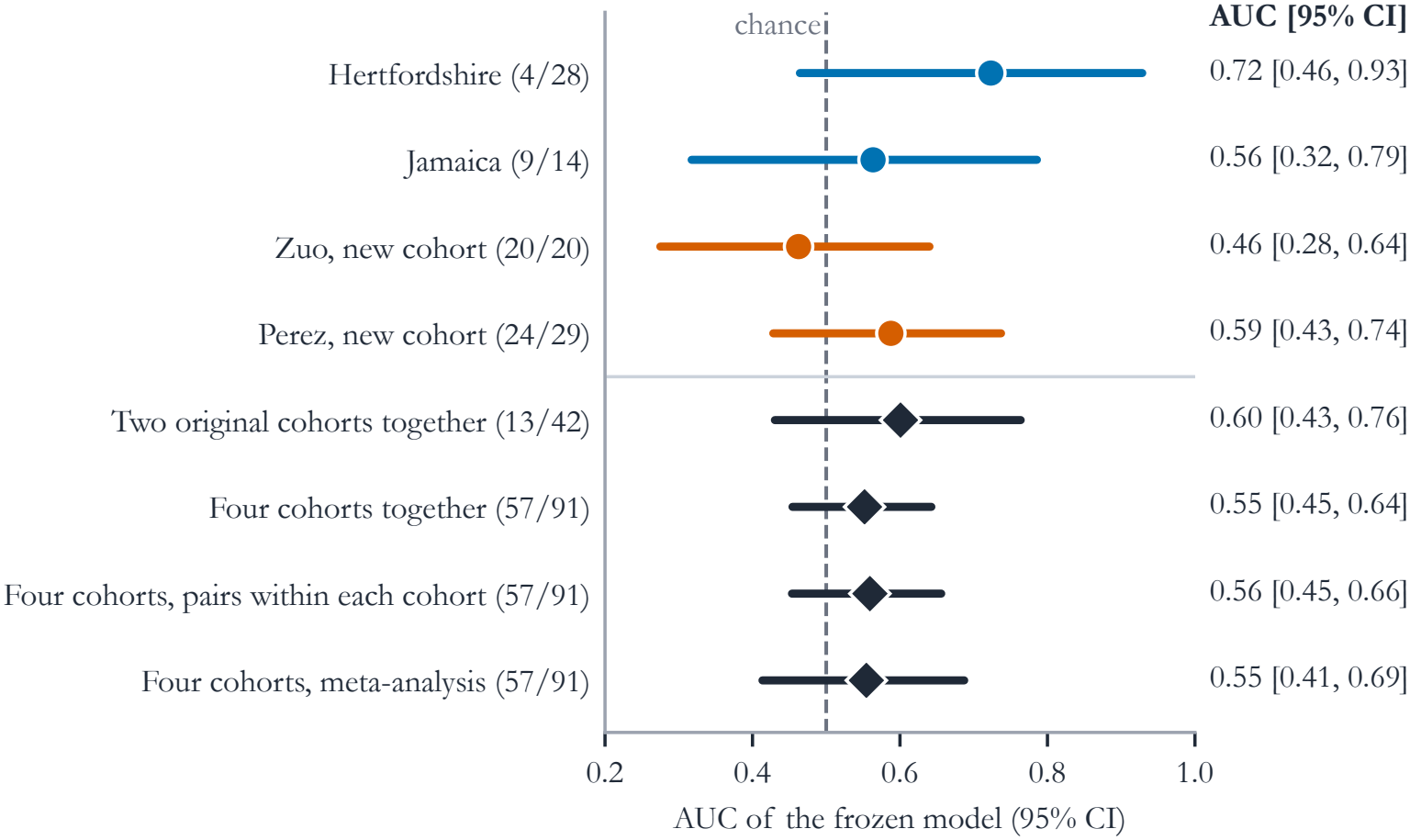
AUC of the frozen model in sarcopenia cohorts. Each row is one cohort; the dot is the AUC and the line is its 95% confidence interval. The dashed line at 0.5 is chance. The numbers in parentheses are cases/controls. Blue: cohorts of Ball *et al.* ^10^; orange: new cohorts; black: cohorts together. The last three rows join the four cohorts: with all pairs of a case and a control, with pairs from the same cohort only, and in a random-effects meta-analysis.

Joining cohorts mixes people measured in different studies, but counting only comparisons within each cohort gave the same answer: the AUC was 0.56 (95% CI: 0.45–0.66), and the random-effects meta-analysis gave 0.55 (95% CI: 0.41–0.69), with no detectable heterogeneity (*I*^2^ = 0%; prediction interval for a new cohort, 0.37–0.73). Hertfordshire and Jamaica come from the same study as Singapore; in the two cohorts from other studies, the AUC was 0.54 (95% CI: 0.42–0.66). Without Zuo, whose source is uncertain (*Limitations*), the AUC was 0.59 (95% CI: 0.48–0.70). Missing genes and age did not explain the result either, and standardizing each gene with the controls of its cohort gave 0.56 (95% CI: 0.46–0.65; **Table 2** and *Appendix*).

The regression was also fitted again in each cohort, only to see the direction of the effects. In three of the four cohorts, PC3, PC4, and PC6 had the same direction as in Singapore, but none was significant. In Zuo the three were reversed, and PC3 was associated with sarcopenia in the opposite direction (*p* = 0.017; *p* = 0.10 after correction for multiple tests). Sex does not explain this reversal (**Table 2**). The signal of sarcopenia was not absent from Zuo: when the full procedure of the paper was run inside Zuo alone, with nested cross-validation, the AUC was 0.82, against 0.54 in Perez. In Zuo, the mouse components separated the groups in a different direction from Singapore, so the model failed to transfer even where a signal existed.

### The model separated aging and disease groups better than sarcopenia groups

The next figure answers one question: in which kind of comparison does the model work best (**Figure 2**)? In panel a, each row is one category and each dot is one cohort. The further right a dot is, the better the model separated the two groups of that cohort; the dashed line at 0.5 is chance, and the short vertical black bar marks the median of the category. If the model detected sarcopenia, the orange row of sarcopenia would be the furthest to the right. It is near the bottom instead, and the rows of disease and aging are the furthest to the right.

**Figure 2.**
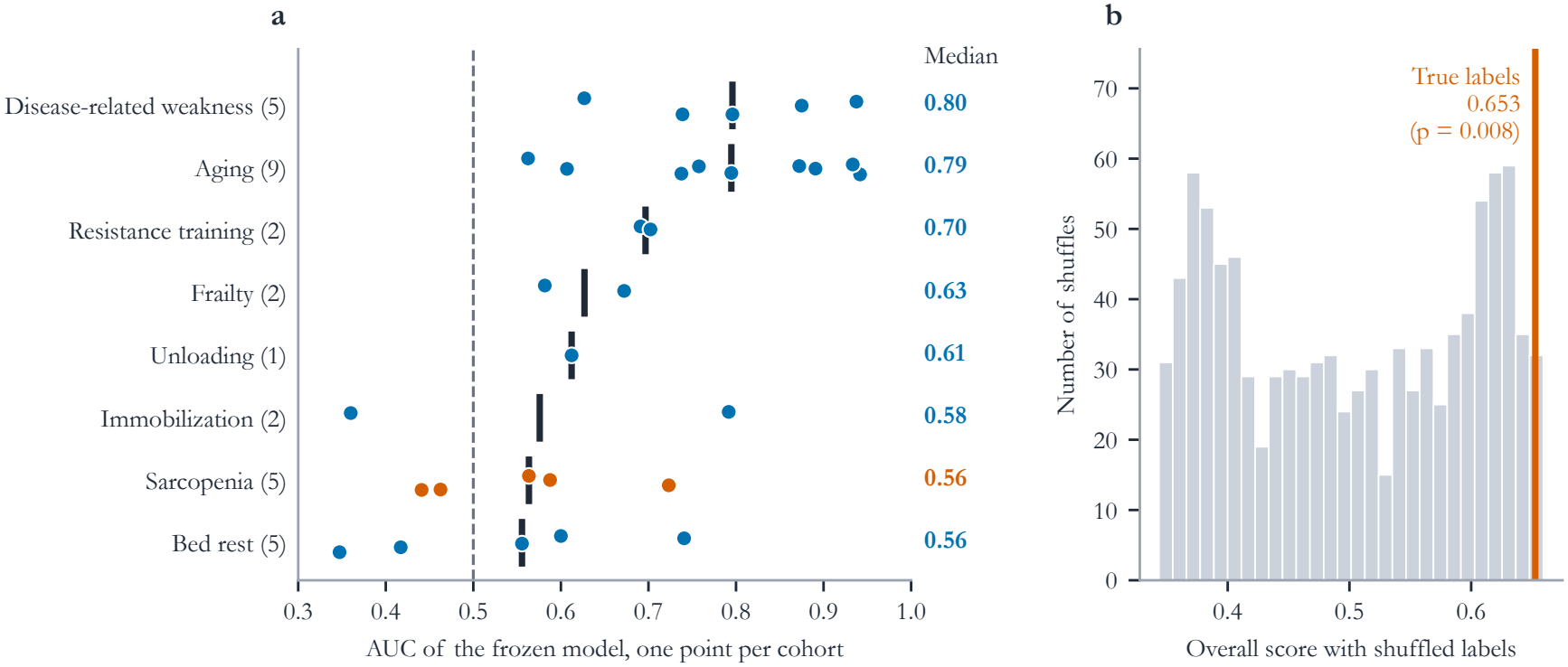
What the frozen model detects. (a) Each row is one category of **Table A2**, with its number of cohorts in parentheses. Each dot is one cohort, placed at the AUC of the frozen model in that cohort: further right means better separation, and the dashed line at 0.5 is chance. The short vertical black bar and the number on the right are the median of the category. Sarcopenia, the condition the model was built for, is in orange. The comparison between categories is exploratory. (b) Overall score (**Equation 3**) of 1,000 models trained with shuffled labels (grey bars) and of the true model (orange line).

In numbers, the same frozen model, trained to recognize sarcopenia, had a median AUC of 0.80 for disease-related weakness and 0.79 for aging, but 0.56 for sarcopenia (**Figure 2a**). The last value is the median of five cohorts. The 0.55 of the previous section joins the people of four of them, without LeanMass, so the two numbers are not the same measure. Before rounding, the difference from sarcopenia was 0.231 for aging (95% CI: 0.12–0.41; *p* = 0.012) and 0.232 for disease-related weakness (95% CI: 0.08–0.44; *p* = 0.016). After Holm correction, both p-values were 0.024. The p-values come from the exact Mann-Whitney test between cohorts; the intervals come from bootstrap resamples of a few cohorts and are only approximate. The correction covers only the two planned comparisons, while eight categories and 47 references were inspected, so these p-values are descriptive. Bed rest had a median AUC of 0.56, and its cohorts were spread between 0.35 and 0.74.

Panel b tests whether the overall score could come from chance. The true model scored 0.653, higher than almost all models trained with shuffled labels (mean of 0.502; one-sided *p* = 0.008; two-sided *p* = 0.016; **Figure 2b**). The shape of the grey bars is also informative. The shuffled models did not stay near 0.5: a quarter of them scored 0.60 or more, and 23% scored 0.40 or less. The three components therefore already contain a strong pattern that changes with aging and disease, and the labels of Singapore mostly decide its direction. In separate categories, no p-value stayed below 0.05 after correction.

The direction of every result stayed the same when the cohorts that could bias them were removed (**Table 2**). The statistical support was fragile, however. With one cohort fewer, the differences between categories were no longer significant after correction, and the same happened when cohorts from the same laboratory were counted once: the differences grew to 0.30 for aging and 0.27 for disease, but both corrected p-values were 0.063. The categories are also not equally hard. Comparing young with old people, or patients with healthy people, is a larger contrast than comparing older people with and without sarcopenia, and 40 of the 47 references of Part 4 also had a higher median AUC for aging than for sarcopenia. The human-only model, which contains no mouse data, shows the same pattern (0.81 for aging and 0.62 for sarcopenia), so much of the gap reflects how hard each comparison is, not a property of the spaceflight components. Platform adds to this: all five sarcopenia cohorts used RNA sequencing, while four of the nine aging cohorts used microarrays, and with RNA sequencing only the difference for aging was 0.17 (*p* = 0.095). Age, which could be adjusted only in some cohorts, changed little (*Appendix*), and standardizing each gene with the controls of its cohort left the ordering unchanged (**Table 2**).

### The model follows energy metabolism, inflammation, and age

The three scores are not independent. In Singapore, PC3 was correlated with PC6 (*r* = 0.76) and with PC4 (*r* = *−*0.63). Taken alone, PC3 was slightly lower in sarcopenia (*p* = 0.55), although its coefficient in the model is positive, and only PC4 differed on its own (*p* = 0.042). The content of each component alone therefore does not describe what the model applies to a new person, and the net gene weights of **Equation 5** were analyzed instead. They reproduced the output of the model in all 31 cohorts (largest difference 2 *×* 10*^−^*^14^ after a constant). In their pre-ranked GSEA, higher expression of oxidative phosphorylation genes lowered the predicted probability of sarcopenia (normalized enrichment score *−*2.02; false discovery rate 0.002), and so did genes of Notch signaling and of the interferon responses. Genes of adipogenesis, epithelial-mesenchymal transition, a set rich in extracellular matrix genes, coagulation, androgen response, and IL-2/STAT5 signaling raised it (false discovery rate below 0.05). Across genes, the net weights agreed more with the mean case-minus-control differences of disease-related weakness (Spearman *ρ* = 0.13) and aging (0.10) than with those of sarcopenia (0.02) or bed rest (*−*0.01). These correlations are small and descriptive, and a weak contrast also gives noisier differences, but their order is the order of the AUCs of **Figure 2a**.

Component by component (**Table A4** in the *Appendix*), the same programs appear. PC3 was high when genes of oxidative phosphorylation, fatty acid metabolism, and the breakdown of branched-chain amino acids were high, and low when genes of inflammation, complement and coagulation, and extracellular matrix were high (false discovery rate below 0.05). PC4 had almost the opposite content, and PC6 had weaker enrichment, mostly in immune signaling. These results recover pathways reported by Ball *et al.* ^10^, such as neuroactive ligand-receptor interaction and complement for PC3 and peroxisome proliferator-activated receptor (PPAR) signaling for PC6.

In Singapore, the OXPHOS score was strongly correlated with the three scores (*r* = 0.83 for PC3, *−*0.55 for PC4, and 0.89 for PC6). The frozen model gave higher probabilities of sarcopenia to people with lower OXPHOS scores (*r* = *−*0.42; *p* = 0.007), and people with sarcopenia had OXPHOS scores 0.55 standard deviations lower than controls. The model is not only an OXPHOS score, however: a score of all Hallmark OXPHOS genes reached an overall score of 0.610 in the panel, against 0.653 for the model (**Table A3**).

In GTEx, the three scores changed with age (*p* = 0.005, 0.003, and 0.005), in the same direction in which people with sarcopenia differ from controls in Singapore. Random gene weightings also changed with age, almost as much: the three components exceeded only 82%, 85%, and 81% of them, and the age effect was significant in 38% of the random weightings, against 5% expected by chance. Aging changes so many muscle genes that many broad patterns follow it.

### No overall advantage of the spaceflight reference

The 47 references were compared on the same 31 cohorts (**Figure 3**). for sarcopenia alone, the condition the model was built for, its median AUC was 0.56, against 0.61 for the mouse muscle references from Earth and 0.62 for the human-only model (**Table A5**). The original model had an overall score of 0.653 (95% CI: 0.587–0.706) and was 11th of 47 (**Table A3**). Its rank depends on how the cohorts are combined, from 4th to 11th (*Appendix*). Three comparisons show what this means.

- **Random models.** The original model was better than the mean of the random models (0.596), but it was at their 76th percentile (one-sided *p* = 0.24), below the 95th percentile required by the plan. This means that PC3, PC4, and PC6 did not significantly outperform random patterns of the same mice: about one random set of directions in four did as well. Leaving out any one of the 31 cohorts kept the original model between the 65th and the 84th percentile.
- **Earth.** The three mouse muscle references from Earth scored 0.675, 0.682, and 0.692. The median was 0.62 for other spaceflight muscles and 0.58 for spaceflight tissues other than muscle. This means that coming from muscle seemed more useful than coming from space: mouse muscle that never left Earth scored as high as most spaceflight references. With only three Earth references, this ranking is descriptive, and the best single reference of all was still a spaceflight muscle, flight-EDL, from the extensor digitorum longus (EDL), a leg muscle (0.713).
- **Human data only.** The human-only model scored 0.655, and the difference from the original model was *−*0.003 (95% CI: *−*0.067 to 0.078). This means that the mouse step gave no detectable improvement: the 40 people of Singapore alone reached the same score, although differences of up to 0.08 cannot be excluded. Resampling people instead of samples in the paired cohorts gave a similar interval (*−*0.075 to 0.058).

**Figure 3.**
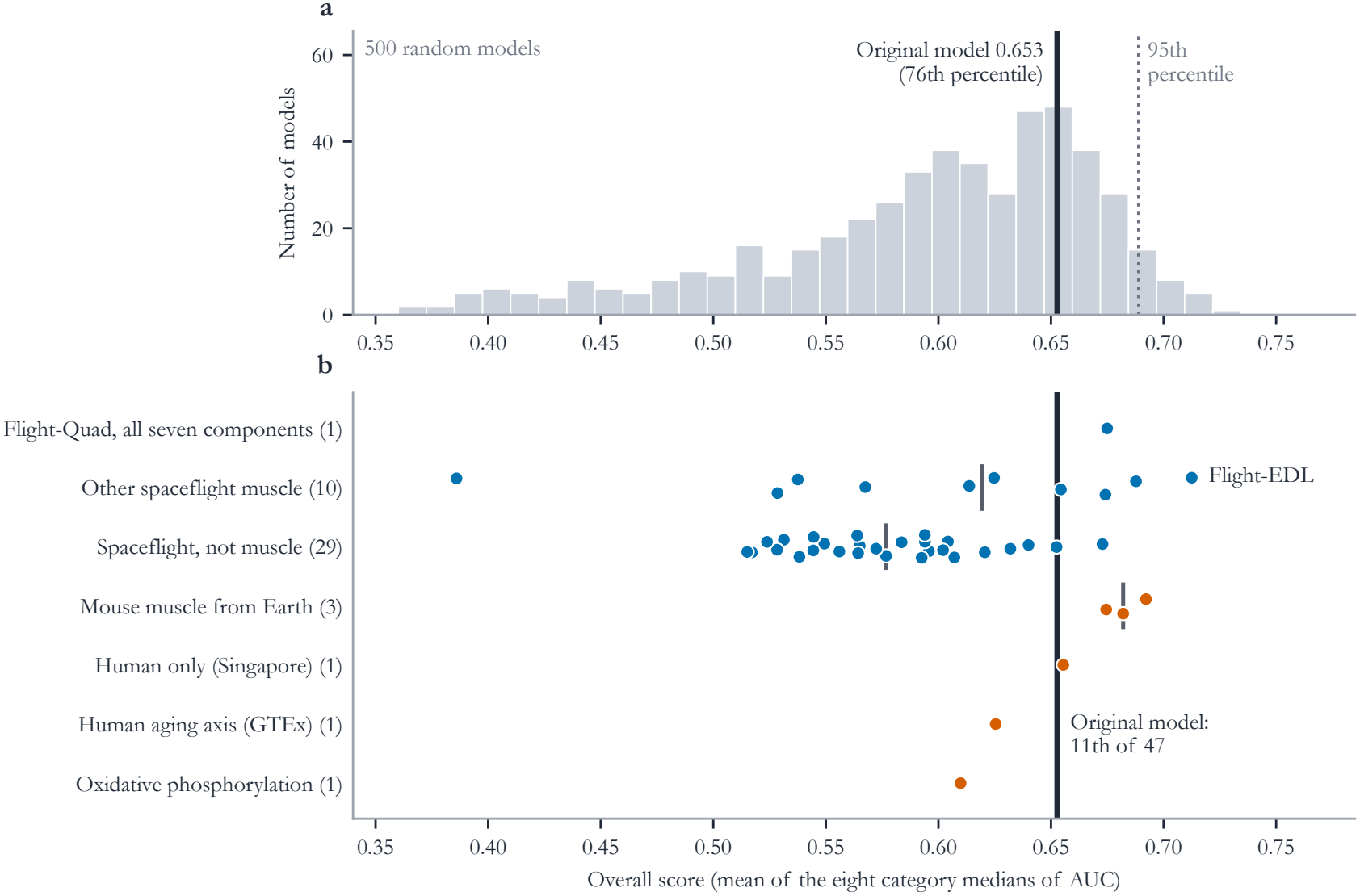
Comparison of references on the same 31 cohorts. (a) 500 random models from the flight-Quad mice. (b) The other 46 references, one point each. Blue: spaceflight; orange: no spaceflight. The black line is the original model, and short bars are medians of groups with more than two references.

Many references had more than three components, which could give them an advantage. With exactly three components for every reference, chosen in Singapore by the LASSO procedure, the original model was 9th of 45 trained references, and the human-only model scored 0.649 (difference 0.004; 95% CI: *−*0.075 to 0.058). The mouse muscle references from Earth still had a higher median (0.674) than the other spaceflight muscles (0.584), and the best reference was a spaceflight tibialis anterior dataset (0.706).

Together, these comparisons show that, in these data, no detectable improvement of the overall score came from spaceflight or from mouse data, compared with mouse muscle from Earth or human data alone. Equivalence was not tested.

The categories one by one are given in **Table A5** of the *Appendix*. The original model was at or above the 95th percentile of the random models for aging, disease-related weakness, and resistance training, so in these categories its components do better than most patterns of the same mice. This was not corrected for eight categories, and the human-only model reached similar values: 0.81 for aging, 0.78 for disease-related weakness, and 0.68 for resistance training.

## DISCUSSION

This paper asked what a machine learning model derived from spaceflight mice detects in human muscle. The answer has three parts. The published regression was reproduced exactly (**Table 4**). The frozen model did not show reliable discrimination of sarcopenia in new people (**Figure 1**). And it separated aging and disease-related weakness better than sarcopenia (**Figure 2**). This is consistent with components that follow broad changes common in aging and disease, and it gives no evidence that they are specific to sarcopenia. Their content supports this reading: the net weights of the model lower the predicted risk when oxidative phosphorylation genes are high and raise it with genes of inflammation, coagulation, and extracellular matrix; these weights resemble the gene changes of disease and aging more than those of sarcopenia, and the components change with age in GTEx. Lower mitochondrial oxidative capacity is also a feature of sarcopenia, ^4^ which may explain the original association.

This finding changes how the original result should be read. A marker of sarcopenia must tell older people with sarcopenia from older people of similar age without it. This was one of the weakest tasks of the model, while its best results came from comparisons between young and old people or between healthy people and patients. Those contrasts are larger, and most other references also found them easier, so the discovery does not show that the model is specific to aging; it does not establish specificity for sarcopenia and suggests that broader biological signals contribute to the discrimination. The shuffled labels show why (**Figure 2b**). Many models trained with wrong labels still scored above 0.60, because the mouse components already carry a strong pattern of aging and disease, and the labels of Singapore mostly chose its direction. Good transfer to aging or disease is therefore not evidence that a model learned sarcopenia. A similar trap was described in breast cancer, where most random gene signatures predicted outcome because they followed one strong shared signal. ^64^ A panel of many conditions, like the one built here, is a direct way to detect it. The three controls of this study answer different questions: shuffled labels test whether the training labels carry information, random directions of the same mice test whether the chosen components are special, and random gene weightings in GTEx test whether any broad pattern follows age. Only the first was clearly passed.

The model did not follow every kind of muscle loss. Bed rest is used on Earth to imitate the effects of weightlessness, ^13^ so a model derived from spaceflight could be expected to detect it. Its median AUC for bed rest was only 0.56, with cohorts between 0.35 and 0.74. Unloading of one leg (0.61) and immobilization (0.58) were also low, while the mouse muscle references from Earth had a median of 0.79 for bed rest (**Table A5**). This low value is not an artifact of ignoring the pairs. Within the same people, the score moved toward the case state after bed rest in a median of only 40% of participants per cohort (from 25% to 78%), and no bed rest cohort had a significant sign test. After 14 days of immobilization in Cast-14d, it moved toward the case state in 71% of people, and training moved it away from the case state in 83% and 70% of the people of the two training cohorts. These categories have few cohorts, and some experiments lasted only 48 hours, so this pattern should be confirmed in larger studies.

One result agrees with Ball *et al.* ^10^: in Cast-14d (14 days of immobilization), PC4 was the only component clearly associated with immobilization here too (*p* = 0.001). Because PC4 is part of the model, the frozen model also separated immobilized muscle from control muscle (AUC of 0.79), although it was trained on sarcopenia. The other immobilization cohort, Knee-2d, lasted 48 hours, has five samples per group, and had an AUC of 0.36. With only two cohorts, the median of this category is uncertain.

For space research, the result is a guide. The shuffled-label test shows that the labels of Singapore set a useful direction, not that this direction needed spaceflight. The tests that address spaceflight directly, random directions of the same mice, mouse muscle from Earth, and human data alone, found no advantage of the spaceflight reference (**Figure 3**), and this did not change when every reference had three components. Spaceflight data were not useless: a spaceflight muscle, flight-EDL, had the best score of all 47 references. But mouse muscle from Earth and human data alone scored similarly to the original model; equivalence was not tested, and differences of about 0.07 in either direction cannot be excluded. future studies that carry spaceflight results to humans should therefore include Earth and human references from the start. Data from astronauts were not available, so how the model works in them remains open.

### Limitations

The comparison between categories was planned after the first results were known, so it is exploratory and needs new cohorts; its corrected p-values rose above 0.05 when one cohort was removed or when cohorts from the same laboratory were counted once. The categories also differ in how hard they are and in platform, and age could be adjusted in only nine cohorts and never in aging, where it is the outcome. The original validation cohorts are small (four and nine cases), so an interval that includes 0.5 does not prove that the model has no effect. The cohorts also differ: the mice are female and most people are male, the muscle of Zuo is not named, and the definitions of sarcopenia vary. Perez has only 68% of the model genes, because only the end of each transcript was read, and keeps 56–62% of the loading energy of the three components. The GEO records of Zuo say that the reads were mapped to the mouse genome, but its reads are registered in SRA as human, and its count file has large counts for genes that exist only in the human genome, such as the HLA genes, and none for genes found only in mice, so the mouse note is most likely an error of the record. Because its muscle is still unknown, the analysis without Zuo is reported next to the main one; it gives the same conclusion for the generalization test and weaker evidence for the comparison between categories (**Table 2**). Twelve of the 31 cohorts are microarrays, and the cohorts were found by targeted searches of GEO and of published papers, not by a systematic search (*Appendix*). The processing follows the original code, and gene-wise standardization may not fully remove differences in sequencing depth or library composition between datasets. Genes were standardized within each cohort, so the model needs a group and cannot score a single patient; standardizing with the controls of each cohort gave the same conclusions, but that check uses the labels of the test cohorts. No sample was repeated across cohorts, but cohorts from the same laboratory could share participants. All trained references learned from the same 40 people, so similar scores do not prove that two references are equal. finally, the PLS-DA validation, the pathway and drug analyses, and the walking model of Ball *et al.* ^10^ were not repeated, and similar gene expression does not prove a common mechanism. These results therefore concern how a classifier derived from the published components transfers to new people; they do not invalidate the broader molecular or biomechanical framework of Ball *et al.* ^10^.

## CONCLUSIONS

The regression of Ball *et al.* ^10^ can be repeated exactly with public data and open code. Tested in new people as a frozen three-component classifier, with genes standardized within each cohort, it did not show reliable discrimination of sarcopenia: in the main analysis, AUCs above 0.64, including the 0.72 seen in the training cohort, were not supported, although a weak effect cannot be excluded. Across 31 cohorts, in exploratory analyses, it separated aging and disease-related weakness better than sarcopenia, and no overall advantage of the spaceflight reference was detected: mouse muscle from Earth and human data alone scored similarly. In these data, specificity for sarcopenia was not demonstrated; the strongest signals came from broad contrasts of aging and disease. The lesson reaches beyond this model. A signature carried from animals to humans should be tested frozen, in new people, against groups of similar age, and next to simple references. The tools built here, open code, a panel of 31 cohorts, and a comparison of 47 references, make these tests possible for other signatures. future work should confirm the discovery in new cohorts and test the model with data from astronauts.

## ACKNOWLEDGMENTS

The authors thank the research groups and participants who made their data public. Ana Alícia Medina conceived the re-analysis, collected and processed the data, and carried out the analyses. Massimiliano Patacchiola supervised the project, advised on the study design and the structure of the manuscript, and revised the text. Claude (Anthropic), an artificial intelligence assistant, was used to write and debug code, run analyses, make figures, and draft and edit text. The authors checked all code, results, and text, and are responsible for them.

## APPENDIX

The tables and the figures below give the details behind the main text.

### Details of the robustness checks

Perez keeps only 56–62% of the loading energy of PC3, PC4, and PC6 (**Equation 4**), but its scores still correlated 0.91 to 0.94 with scores from all genes, and a model trained again with only its genes gave an AUC of 0.57, against 0.59 for the frozen model. The cases of Zuo and Perez are about four years older than their controls, and adjusting for age changed their AUCs by *−*0.02 and *−*0.01. Sex does not explain the low AUC of Zuo by itself: the AUC was 0.36 in the men (95% CI: 0.14–0.62) and 0.55 in the women (95% CI: 0.28–0.81), and the model was trained only with men. With 10 cases and 10 controls each, these two intervals are wide and include 0.5. Age could be adjusted in only two disease cohorts, where it changed the AUC by +0.03 on average, and in two frailty cohorts, where it lowered it by 0.05. The rank depended on how the cohorts were combined: it was 9th with the mean of the 31 AUCs, whether or not weighted by sample size, 4th with their median, and 10th with the mean of the category means, and the human-only model was ahead in two of these four alternatives. With three components for every reference chosen by the first rule (the first three components), instead of the LASSO rule, the original model was 10th.

### Age and sex of the sarcopenia cohorts

Mean age (standard deviation) of cases and controls was 72.8 (4.2) and 70.2 (4.1) years in Singapore, 74.0 (3.4) and 72.2 (2.3) in Hertfordshire, 76.8 (7.9) and 76.4 (7.4) in Jamaica, 71.6 (8.2) and 67.6 (6.9) in Zuo, 76.9 (7.4) and 72.4 (7.1) in Perez, and 80.5 (1.0) and 80.6 (1.1) in LeanMass. The first three cohorts and Perez have only men; Zuo has 10 men and 10 women in each group, and LeanMass 11 men and 11 women among the cases and 22 men and 18 women among the controls. Age is recorded in 16 of the 32 cohorts; the age and sex of every group are in the repository.

### Search for cohorts

The cohorts were found by targeted searches, not by a systematic review. A recorded search of GEO, with queries for 11 conditions of muscle loss, returned 174 series; after screening, it supplied seven of the 27 panel cohorts. The two new sarcopenia cohorts and the other 20 panel cohorts were found by targeted searches of GEO and of published papers whose queries were not recorded. A cohort was accepted when it was human, came from the vastus lateralis (except Zuo), had public expression data with sample labels, and had a case and a control group that could be defined from the sample descriptions. The search record is in the repository.

### Other pre-specified analyses

Three further analyses of this project were written down before they were run and are reported here for completeness. The plan of Part 3 included a split of the variation of the 47 *×* 31 matrix of AUCs: the evaluation cohort explained 21%, the reference 18%, and 61% remained, so which cohort is tested matters slightly more than which reference is used. Earlier, PC2, the component selected by LASSO but not significant in the original regression, was tested in an independent frailty cohort, frailty-2, with a plan saved before its expression data were downloaded; the prediction failed (one-sided *p* = 0.67). A third plan tested whether an oxidative phosphorylation pathway score transfers between cohorts more consistently than the components. Its primary prediction failed (pooled effect *−*0.52 standard deviations, *p* = 0.15, *I*^2^ = 79%), and so did its two secondary predictions in human cohorts.

The plans and results are in the repository.

**Figure A1.**
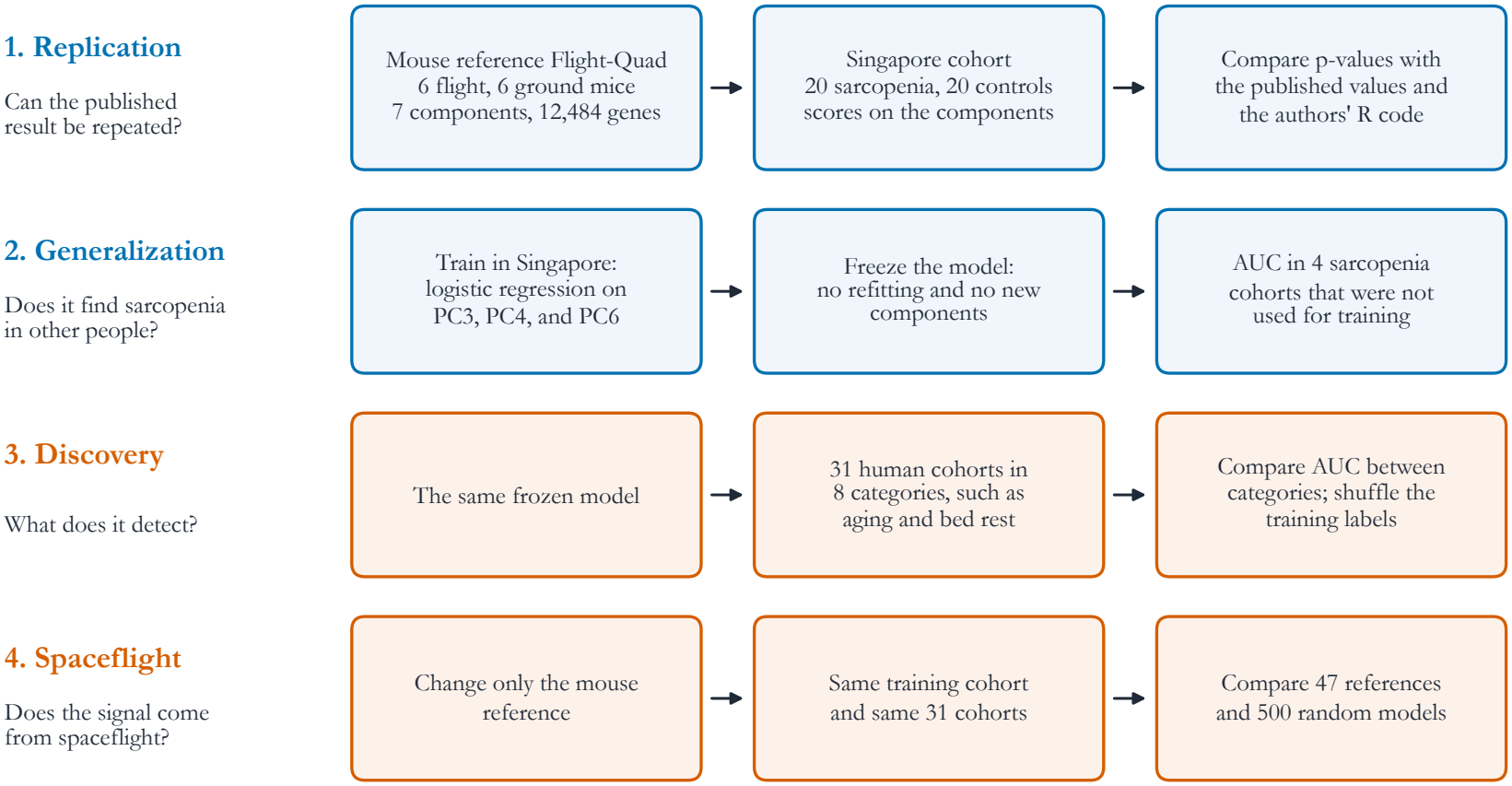
The four parts of the study. Blue parts test the original claim. Orange parts ask what the model detects and where its signal comes from.

**Figure A2.**
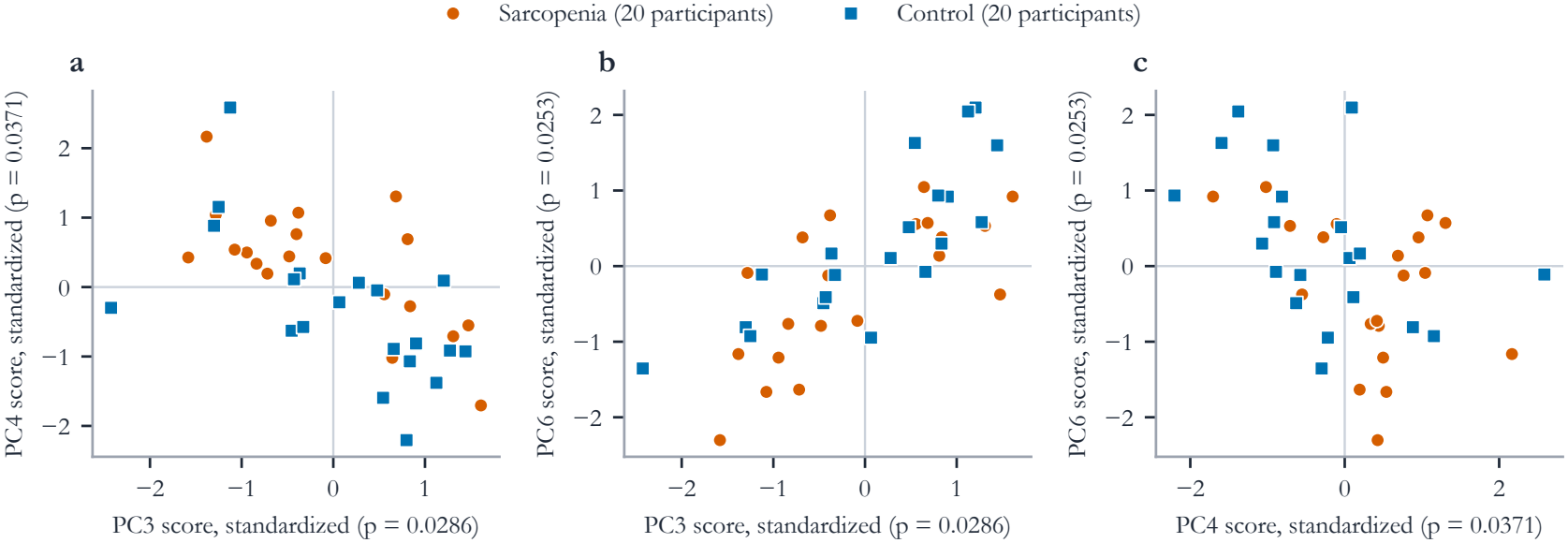
Scores of the Singapore participants on the three spaceflight components. Each point is one person. The p-values are those of the regression with PC2, PC3, PC4, and PC6.

**Table A1.** Status of each analysis. The plans and hashes are in the repository of this study.

| **Analysis** | **Status** | **When the plan was written** | **Plan fixed by** |
|---|---|---|---|
| Part 1, replication | Confirmatory | Defined by the published analysis and the authors’ code | The original code |
| Part 2, frozen model in new cohorts | Confirmatory | Model and components fixed by the published claim; nothing chosen with the new cohorts | Published claim; configuration file (not hashed) |
| Part 3, categories | Exploratory | After the category medians were known | SHA-256 hash |
| Part 4, 47 references | Pre-specified | Before any alternative reference was evaluated; results of the original model already known | SHA-256 hash |
| Additional analyses (Table 2) | Exploratory checks | After the main results were known, before these analyses were run | SHA-256 hash |
| Earlier tests (PC2; pathway score) | Pre-specified | Before the data were downloaded or the scores computed | SHA-256 hash |
| Checks added after the later review (standardization; net weights; precision; Zuo records) | Exploratory checks | After all main results were known | Not hashed; scripts in the repository |

**Table A2.**
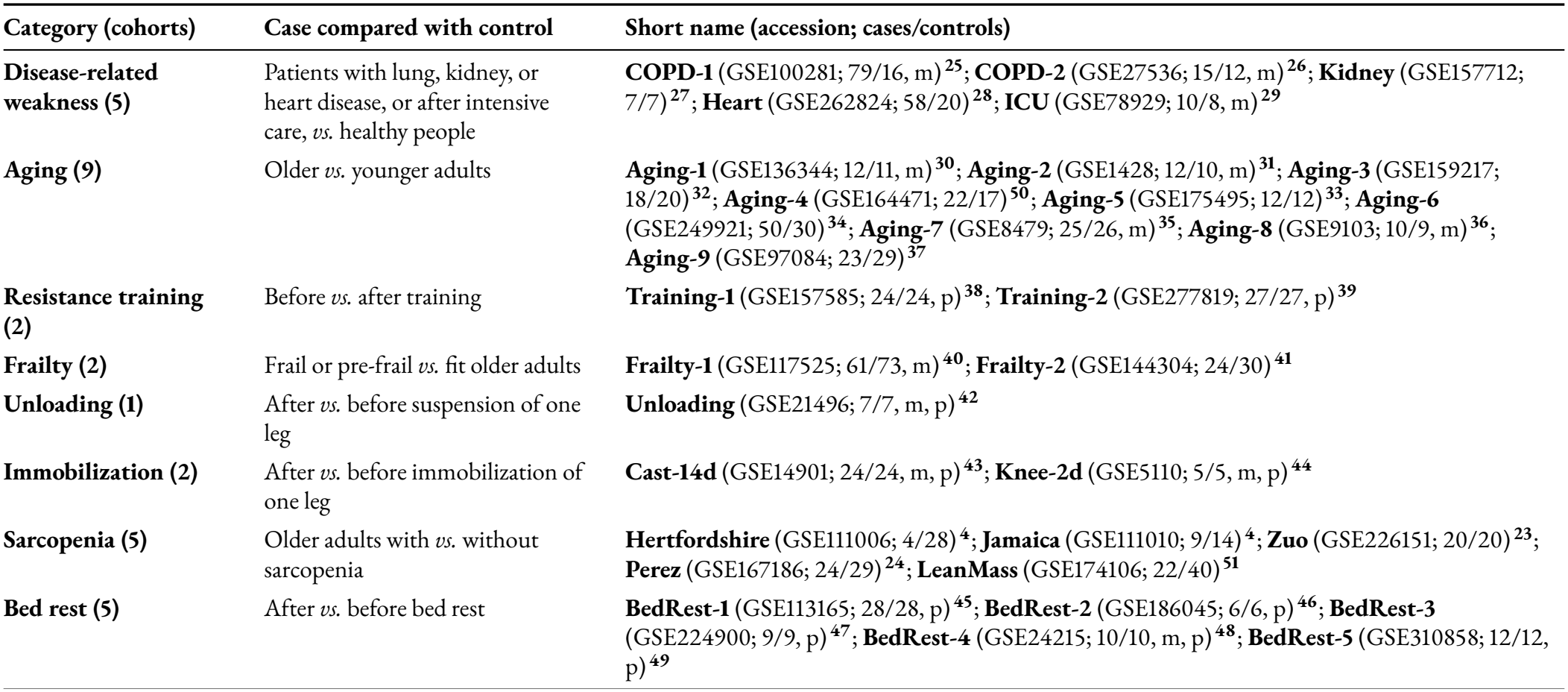
The 31 evaluation cohorts. Singapore is not included because it trains the model. COPD: chronic obstructive pulmonary disease; ICU: intensive care unit. m: microarray; all others are RNA sequencing. p: paired design, in which the same people gave samples in both conditions. The superscript number after each cohort is its original study.

| **Category (cohorts)** | **Case compared with control** | **Short name (accession; cases/controls)** |
|---|---|---|
| **Disease-related weakness (5)** | Patients with lung, kidney, or heart disease, or after intensive care, *vs.* healthy people | **COPD-1** (GSE100281; 79/16, m)<sup>**25**</sup>; **COPD-2** (GSE27536; 15/12, m)<sup>**26**</sup>; **Kidney** (GSE157712; 7/7)<sup>**27**</sup>; **Heart** (GSE262824; 58/20)<sup>**28**</sup>; **ICU** (GSE78929; 10/8, m)<sup>**29**</sup> |
| **Aging (9)** | Older *vs.* younger adults | **Aging-1** (GSE136344; 12/11, m)<sup>**30**</sup>; **Aging-2** (GSE1428; 12/10, m)<sup>**31**</sup>; **Aging-3** (GSE159217; 18/20)<sup>**32**</sup>; **Aging-4** (GSE164471; 22/17)<sup>**50**</sup>; **Aging-5** (GSE175495; 12/12)<sup>**33**</sup>; **Aging-6** (GSE249921; 50/30)<sup>**34**</sup>; **Aging-7** (GSE8479; 25/26, m)<sup>**35**</sup>; **Aging-8** (GSE9103; 10/9, m)<sup>**36**</sup>; **Aging-9** (GSE97084; 23/29)<sup>**37**</sup> |
| **Resistance training (2)** | Before *vs.* after training | **Training-1** (GSE157585; 24/24, p)<sup>**38**</sup>; **Training-2** (GSE277819; 27/27, p)<sup>**39**</sup> |
| **Frailty (2)** | Frail or pre-frail *vs.* fit older adults | **Frailty-1** (GSE117525; 61/73, m)<sup>**40**</sup>; **Frailty-2** (GSE144304; 24/30)<sup>**41**</sup> |
| **Unloading (1)** | After *vs.* before suspension of one leg | **Unloading** (GSE21496; 7/7, m, p)<sup>**42**</sup> |
| **Immobilization (2)** | After *vs.* before immobilization of one leg | **Cast-14d** (GSE14901; 24/24, m, p)<sup>**43**</sup>; **Knee-2d** (GSE5110; 5/5, m, p)<sup>**44**</sup> |
| **Sarcopenia (5)** | Older adults with *vs.* without sarcopenia | **Hertfordshire** (GSE111006; 4/28)<sup>**4**</sup>; **Jamaica** (GSE111010; 9/14)<sup>**4**</sup>; **Zuo** (GSE226151; 20/20)<sup>**23**</sup>; **Perez** (GSE167186; 24/29)<sup>**24**</sup>; **LeanMass** (GSE174106; 22/40)<sup>**51**</sup> |
| **Bed rest (5)** | After *vs.* before bed rest | **BedRest-1** (GSE113165; 28/28, p)<sup>**45**</sup>; **BedRest-2** (GSE186045; 6/6, p)<sup>**46**</sup>; **BedRest-3** (GSE224900; 9/9, p)<sup>**47**</sup>; **BedRest-4** (GSE24215; 10/10, m, p)<sup>**48**</sup>; **BedRest-5** (GSE310858; 12/12, p)<sup>**49**</sup> |

**Table A3.** The 47 references ranked by overall score (**Equation 3**) in the 31 cohorts. Sf muscle: spaceflight muscle; Sf other: spaceflight tissue other than muscle; Earth muscle: mouse muscle from Earth; Human: references without mouse data. OSD and GSE are the accession codes in the NASA Open Science Data Repository and GEO.

| **Rank** | **Reference** | **Type** | **Score** |
|---|---|---|---|
| 1 | Flight-EDL (OSD-665) | SF muscle | 0.713 |
| 2 | Earth-Aged (GSE305875) | Earth muscle | 0.692 |
| 3 | Tibialis anterior (OSD-576) | SF muscle | 0.688 |
| 4 | Earth-Unloading (GSE237099) | Earth muscle | 0.682 |
| 5 | Flight-Quad, all seven PCs | SF muscle | 0.675 |
| 6 | Earth-Denervation (GSE312514) | Earth muscle | 0.675 |
| 7 | Quadriceps (OSD-326) | SF muscle | 0.674 |
| 8 | Eye (OSD-100) | SF other | 0.673 |
| 9 | Human only, PCs of Singapore | Human | 0.655 |
| 10 | Gastrocnemius (OSD-101) | SF muscle | 0.654 |
| 11 | **Original model**, PC3+PC4+PC6 of Flight-Quad | SF muscle | **0.653** |
| 12 | Eye (OSD-162) | SF other | 0.652 |
| 13 | Brain (OSD-352) | SF other | 0.640 |
| 14 | Adrenal (OSD-512) | SF other | 0.632 |
| 15 | GTEx aging axis | Human | 0.625 |
| 16 | Quadriceps (OSD-666) | SF muscle | 0.625 |
| 17 | Liver (OSD-137) | SF other | 0.621 |
| 18 | Soleus (OSD-770) | SF muscle | 0.614 |
| 19 | OXPHOS score | Human | 0.610 |
| 20 | Kidney (OSD-163) | SF other | 0.607 |
| 21 | Kidney (OSD-513) | SF other | 0.604 |
| 22 | Heart (OSD-599) | SF other | 0.602 |
| 23 | Liver (OSD-463) | SF other | 0.596 |
| 24 | Spleen (OSD-246) | SF other | 0.594 |
| **Rank** | **Reference** | **Type** | **Score** |
| 25 | Femoral skin (OSD-241) | SF other | 0.594 |
| 26 | Dorsal skin (OSD-243) | SF other | 0.593 |
| 27 | Lung (OSD-248) | SF other | 0.584 |
| 28 | Liver (OSD-48) | SF other | 0.584 |
| 29 | Retina (OSD-397) | SF other | 0.577 |
| 30 | Thymus (OSD-515) | SF other | 0.572 |
| 31 | Gastrocnemius (OSD-419) | SF muscle | 0.568 |
| 32 | Adrenal (OSD-98) | SF other | 0.565 |
| 33 | Liver (OSD-245) | SF other | 0.564 |
| 34 | Kidney (OSD-102) | SF other | 0.564 |
| 35 | Adrenal (OSD-161) | SF other | 0.556 |
| 36 | Spleen (OSD-420) | SF other | 0.549 |
| 37 | Thymus (OSD-244) | SF other | 0.545 |
| 38 | Colon (OSD-247) | SF other | 0.544 |
| 39 | Dorsal skin (OSD-240) | SF other | 0.538 |
| 40 | Tibialis anterior (OSD-105) | SF muscle | 0.538 |
| 41 | Retina (OSD-255) | SF other | 0.531 |
| 42 | EDL (OSD-99) | SF muscle | 0.529 |
| 43 | Lung (OSD-464) | SF other | 0.528 |
| 44 | Cerebellum (OSD-525) | SF other | 0.524 |
| 45 | Thymus (OSD-421) | SF other | 0.517 |
| 46 | Spleen (OSD-506) | SF other | 0.515 |
| 47 | Soleus (OSD-104) | SF muscle | 0.386 |

**Table A4.**
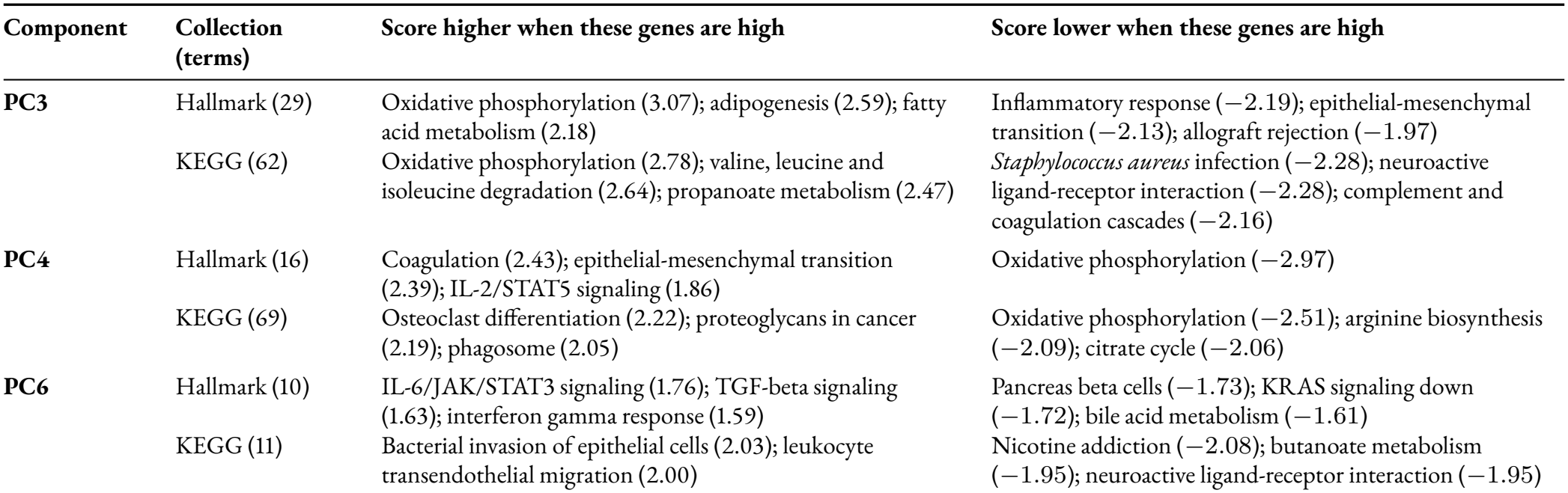
Pathways of the three components of the original model, from pre-ranked GSEA of the published loadings. Each cell gives the three terms with the largest normalized enrichment score (in parentheses) on that side, among terms with false discovery rate below 0.05; the number of such terms is in the second column. The full results are in the repository.

**Table A5.** Median AUC by category. Earth mouse muscle is the median of three references. The last row is the overall score of **Equation 3**; for Earth mouse muscle it is the median of the three overall scores.

| **Category** | **Cohorts** | **Original model** | **Percentile among random models** | **Earth mouse muscle** | **Human only** | **GTEx aging axis** |
|---|---|---|---|---|---|---|
| **Disease-related weakness** | 5 | 0.80 | 95 | 0.69 | 0.78 | 0.50 |
| **Aging** | 9 | 0.79 | 97 | 0.83 | 0.81 | 0.88 |
| **Resistance training** | 2 | 0.70 | 97 | 0.57 | 0.68 | 0.54 |
| **Frailty** | 2 | 0.63 | 85 | 0.57 | 0.57 | 0.60 |
| **Unloading** | 1 | 0.61 | 72 | 0.61 | 0.45 | 0.49 |
| **Immobilization** | 2 | 0.58 | 34 | 0.76 | 0.68 | 0.74 |
| **Sarcopenia** | 5 | 0.56 | 63 | 0.61 | 0.62 | 0.59 |
| **Bed rest** | 5 | 0.56 | 32 | 0.79 | 0.65 | 0.67 |
| **Overall score** | 31 | 0.653 | 76 | 0.682 | 0.655 | 0.625 |

